# A first-in-class HTR1B antagonist LB-208 for Acute Myeloid Leukemia

**DOI:** 10.64898/2026.12.03.769899

**Authors:** José M. Carbó, Lise Clément-Demange, Josep Maria Cornet-Masana, Antònia Banús-Mulet, Laia Cuesta-Casanovas, Jennifer Delgado-Martínez, Francesc Solé, Juan Camacho, Julio Castro, Christoph Klade, Luis Ruiz-Ávila, Ruth M. Risueño

## Abstract

Although the treatment landscape for acute myeloid leukemia (AML) has significantly improved in recent years, survival in unfit and relapse/refractory patients remains poor, highlighting the need for new therapeutic approaches. The serotonin receptor 1B (HTR1B) has emerged as a promising target for cancer, especially AML. A medicinal chemistry program was conducted to generate new chemical entities with selective HTR1B antagonism. Pharmacologically, the lead compound LB-208 increases intracellular cAMP. Treatment of leukemic primary cells or cell lines with LB-208 results in a decrease of the clonogenic capacity *ex vivo*, indicating an effect on the clonogenic leukemic progenitor compartment. Overexpression of HTR1B in leukemia cells increases their sensitivity to LB-208. Consistently, cell lines and primary cells expressing higher levels of HTR1B are more sensitive to LB-208. LB-208 synergized with currently approved chemotherapeutics *in vitro*, and its combination with cytarabine was at least additive in *in vivo* xenotransplantation mouse models. In concordance with the significant overexpression of HTR1B in several cancer cells, as compared to their healthy counterparts, preliminary data suggests that LB-208 may exert an anti-neoplastic therapeutic effect in several cancer types. LB-208 is the first HTR1B antagonist developed as an antileukemic agent. The preclinical data, together with oral systemic exposure in the active range and tolerability on repeated dosing in two species, support the further validation of LB-208 in a clinical setting for AML patients.

## INTRODUCTION

The serotonin receptor 1B (HTR1B) has emerged as a new promising target for leukemia, especially acute myeloid leukemia (AML). HTR1B is overexpressed in AML cells, and its inhibition induces programmed cell death and terminal differentiation. Moreover, reduction of the clonogenic and self-renewal capacity of leukemia stem cells (LSCs) is observed upon HTR1B signaling disruption (1). In addition, AML cells induce a pro-inflammatory response on osteoblasts, supporting leukemia progression, via the kynurenine-HTR1B axis. Indeed, HTR1B deletion in osteoblasts prevents AML progression and increases survival in preclinical mouse models (2). No significant cancer-related phenotype changes have been described in the knock-out HTR1B mouse model (3). These studies highlight HTR1B as a dual therapeutic target: directly impairing LSC survival and indirectly impairing the leukemia-supportive bone marrow niche.

Despite HTR1B being described as a promising therapeutic target in several diseases (4), especially in the neural system, neither antagonists nor reverse agonists are reported in clinical trials. SB-216641 (5) and SB-224289 (6) are both highly selective antagonists of HTR1B, extensively used in neuroscience research with demonstrated anxiolytic effects in animal models. Due to their original purpose, both compounds have limited bioavailability and prolonged neurological effects under healthy conditions and were not developed or formulated for systemic antineoplastic use. We here describe LB-208 as the first-in-class HTR1B antagonist developed for the treatment of cancer and, to our knowledge, the first HTR1B antagonist to enter clinical development as an anticancer therapy.

HTRs belong to the G protein-coupled receptor superfamily, except for the ligand-gated Na^+^/K^+^ ion channel HTR3. HTR1B couples to G i, leading to inhibition of adenylate cyclase, reduced cAMP levels upon activation, and activation of the PI3K/Akt signaling pathway (4,7,8). HTR1B exists in a dynamic equilibrium between the inactive and active conformation. While the inactive conformation (R) is typically energetically favored, ligand binding induces a shift towards the active conformation (R*), enabling receptor-mediated signaling (9). Constitutive activity in HTR has been reported in several subtypes, suggesting that a given receptor can be spontaneously active in the absence of ligand occupancy (stabilization of the R* conformation), both in normal and/or pathological conditions (10), although the existence of this activity in HTR1B is still controversial. Adding a further fine-tuning mechanism, HTR1B forms homodimers (11) and heterodimers (12) with highly homologous HTR1D.

AML is a highly heterogeneous and aggressive hematologic malignancy characterized by clonal proliferation of myeloid precursors in bone marrow. AML is composed of phenotypically distinct subclones, which are continually evolving. Standard therapy for fit AML patients consists of cytarabine and an anthracycline, the backbone induction therapy used for five decades (13). Additionally, several targeted therapies have recently been approved for AML, although broad clinical benefit is still under evaluation. While significant advances in the pathophysiology of AML have been made in recent years, treatment resistance and relapse episodes remain major challenges to achieving long-term remission (14,15) and require the development of new therapeutic strategies.

Here, we describe a novel HTR1B antagonist platform and characterize its antileukemic effect *in vitro* and *in vivo*, with particular focus on the lead compound LB-208.

## MATERIALS AND METHODS

### Chemical compounds

The compounds LB-193, LB-208 and LB-214 were designed and synthesized by Palobiofarma S.L. (Barcelona, Spain).

### Cancer cell lines and cell cultures

NCI-60 human tumor cell lines were obtained from ATCC. The AML cell lines used in this study were MonoMac-1, HL-60, KG-1, SKM-1, U-937, Molm-13 and Kasumi-1, together with MonoMac-1 cells transduced with an empty vector or with wildtype HTR1B (1,16). All cell lines were cultured under standard conditions (RPMI-1640 supplemented with 10% FBS, 2 mM L-glutamine, 10 mM HEPES, 1 mM sodium pyruvate, and 4.5 g/L glucose) and tested monthly for mycoplasma contamination.

### Drugs and antibodies

All drugs were resuspended in DMSO (Sigma-Aldrich) according to manufacturer’s specifications. SB-224289, SB-216641, and WAY-100135 were purchased from Sigma Aldrich.

### Primary samples

Primary AML samples were obtained at diagnosis, before the administration of any antileukemic therapy, from patients diagnosed at Hospital Clínic of Barcelona (Spain) and Hospital Germans Trias i Pujol (Badalona, Spain). AML diagnosis, classification and risk stratification were based on the 2016 revision of the World Health Organization classification of myeloid neoplasms and acute leukemia (17), which was the framework in force when this cohort was collected and annotated. Clinical characteristics of AML patients are summarized in Table 1. All patients provided written informed consent in accordance with the Declaration of Helsinki, and the study was approved by the corresponding ethics committees. Mononuclear cells (MNCs) were isolated by Ficoll density gradient centrifugation (GE Healthcare). Blood mature MNCs were isolated from healthy-donor buffy coats provided by Banc de Sang i Teixits (BSiT, Barcelona, Spain).

**Table 1.** AML primary samples information.

| **Num** | **Type** | **Gen** | **Age, year** | **WHO subtype** | **WBC, x10^9 cells/L** | **% Blasts PB** | **% Blasts BM** | **Karyotype** | **Additional molecular features** | **Risk** | **Refract** | **% HTR1B+** |
|---|---|---|---|---|---|---|---|---|---|---|---|---|
| #63 | LA | F | 44 | AML with mutated *NPM1* | 159 | 76 | 80 | N/A | NPM1mut | Fav | No | 98.4 |
| #98 | LA | F | 63 | AML with mutated *NPM1* | 384 | 100 | 94 | N/A | FLT3-ITD, DNMT3Amut, IDH2mut | Int | No | 80.1 |
| #133 | LA | M | 40 | AML with mutated *NPM1* | 109 | 96 | 93 | N/A | N/A | Int | N/A | N/A |
| #148 | BM | M | 48 | AML, NOS without maturation | 40 | 95 | 85 | 47,XY,<br>+11[13]/46,XY[7] | IDH2mut, DNMT3Amut, NF1mut | Int | Yes | N/A |
| #149 | BM | M | 15 | AML with myelodysplasia related changes | 9.7 | 65 | 65 | 47,XX,<br>+8[6]/46,XX[12] | FLT3-ITD (high ratio), WT1 | Adv | No | N/A |
| #152 | PB | M | 84 | AML with myelodysplasia related changes | 36 | 84 | 66 | 46,XY,del(20)(q11q13)[5]/48,XY,+8,del(20)(q11q13),+21[15] | JAK2mut, IDH2mut, SRSF2mut,<br>ETV6-MN1 | Int | PC | 15 |
| #153 | BM | M | 72 | AML with mutated *NPM1* | 3.5 | 16 | 38 | 46,XY | NPM1mut,<br>FLT3-ITD, IDH2mut, RUNX1mut, WT1mut, IDH1mut, DNMT3Amut | Fav | N/A | 53.75 |

\*Adv: adverse, BM: bone marrow, F: female, Fav: favorable, Gen: gender, Int: intermediate, LA: leukapheresis, M: male, Num: number, WBC: white blood cells count, WHO: World Health Organization; Refract: Primary refractoriness; N/A: not available; PC: Palliative care; HTR1B+: frequency of HTR1B-positive cells within the blast gate

### Cytotoxicity assay

3 x 10^5^ (72h assays in cell lines), 7 x 10^5^ (48h assays in cell lines) or 10 x 10^5^ (primary AML, healthy donor buffy coats) cells per mL were cultured in 96-well plates and all drugs were added at the indicated concentrations. Cell viability was measured by 7-AAD (eBioscience) exclusion and Hoechst33342 (Sigma-Aldrich) positivity staining by flow cytometry, and cell count was obtained by volume. In experiments with primary cells, analyses were performed inside the blast population as detected by blast gates (CD45low SSCint). Cytometric experiments were performed with a FACSCanto II cytometer (Becton Dickinson) and analyses were done using FlowJo software.

### In vivo studies

NOD/SCID 12–15-week-old female mice were obtained from the Harlan Laboratories (Envigo) and underwent a mandatory 1-week acclimatization period. Each mouse was inoculated subcutaneously in the flank region on day 0 with 1 x 10^6^ tumor cells in 0.1 mL of 1X PBS mixed with Matrigel (1:1). Treatments were initiated when tumor volume reached 50-150 mm^3^ (day 5). Mice were then treated as indicated in the figures. Tumor volumes were measured every 3 - 4 days in two dimensions using an electronic caliper, and the volume data are expressed in mm^3^ using the formula: V = a x b^2^ where a and b are the long and short diameters of the tumor, respectively. For IP administration, compounds were dissolved in DMSO and diluted in saline prior to injection. For OG treatments, drugs were solubilized 5% NMP (Sigma-Aldrich, #M79603), 5% Solutol HS-5 (Sigma-Aldrich, #42966), 10% PEG-400 (Sigma-Aldrich, #06855), and 80% 1X PBS. On day 5, the first day of treatment, once tumors had reached the target volume of 50-150 mm^3^, animals were randomly allocated to five treatment groups of five animals each (vehicle; LB-208 45 mg/kg twice daily; LB-208 45 mg/kg once daily; cytarabine 25 mg/kg subcutaneously; and LB-208 45 mg/kg once daily combined with cytarabine 25 mg/kg). Thirty animals were inoculated to yield the twenty-five study animals required; animals whose tumors had not reached 50 mm^3^ by day 5 were excluded before allocation, no animal was excluded after allocation, and no study deviations were recorded. Group size was based on the tumor growth variability observed previously in this model and was not formally powered for the interaction term. Investigators were not blinded to treatment allocation; tumor volume was recorded with an electronic caliper as an objective quantitative endpoint. Humane endpoints were a tumor volume of 2000 mm^3^, body weight loss exceeding 20%, or 30 days on study, whichever occurred first. All procedures were performed at Altogen Labs.

For the systemic model, NSG mice aged 7–9 weeks were conditioned with busulfan (30 mg/kg intraperitoneally) and injected intravenously with 10^6^ MonoMac-1 cells stably expressing luciferase (Luc+ MonoMac-1). Animals were assigned to three per arm: vehicle and LB-208 45 mg/kg by oral gavage. Leukemic burden was followed by bioluminescence imaging on days 5, 8, 10 and 12 after D-luciferin (15 mg/kg intraperitoneally), with dorsal and ventral acquisitions summed to give total photon flux. Dosing was given from day 5 to day 9 only and was not maintained for the remainder of the observation period. Imaging after day 12 was not included in the analysis. This was an exploratory pilot study: group size was not based on a power calculation, no animal was excluded and investigators were not blinded to allocation. Humane endpoint was body weight loss exceeding 20%.

### Pharmacokinetics

Pharmacokinetics of LB-208 were determined in female NOD-SCID mice after a single oral gavage dose of 15 or 45 mg/kg, formulated in the vehicle used for the efficacy studies (5% NMP, 5% Solutol HS-15, 10% PEG-400, 80% saline). Blood was sampled by composite design with three animals per time point, concentrations were determined by LC-MS/MS and parameters derived by non-compartmental analysis (Eurofins Advinus).

### Repeat-dose toxicology

Two GLP repeat-dose studies were conducted to ICH S9 and M3(R2). Beagle dogs received LB-208 at 100, 200 or 300 mg/kg/day by oral gavage once daily for 28 days, formulated in 0.5% w/v sodium carboxymethylcellulose with 0.5% v/v Tween 80 at 5 mL/kg, with a 14-day recovery period for the control and high-dose groups. Assessments comprised clinical signs, body weight, food consumption, ophthalmology, formal neurological examination, hematology, clinical chemistry, toxicokinetics, organ weights, macroscopic and microscopic pathology, and bone marrow collected from femur and sternum for histopathology and smear evaluation. Sprague-Dawley rats received 100, 300 or 600 mg/kg/day for 7 days, the high-dose group being dosed only to day 5 because of intolerance.

### cAMP determination

The AlphaScreen cAMP assay kit (Perkin Elmer #6760635) was used in this study. MonoMac-1/HTR1B-transfected cells were resuspended in stimulation buffer at 4 million cells/mL (10000 cells/well). All assays were performed in white, opaque 384-well plates (Perkin Elmer, #6007290) in a final volume of 25 µL. Standard curves were performed in triplicates by the addition of 5 µL of acceptor beads and 5 µL of cAMP at different concentrations ranging from 1 µM to 10 pM final concentration. For antagonist assays, cells were pre-incubated for 30 minutes with 2.5 µL of antagonist prior to stimulation with 2.5 µL of a mix of forskolin and 5-HT solution. Finally, 15 µL of detection mix (biotin-cAMP/streptavidin donor beads pre-mixed for 30 minutes in detection buffer) was added to each well and incubated for 1h at RT in the dark. AlphaScreen signal was detected using an EnVision microplate reader (Perkin Elmer).

### Synergy calculation

Synergy was calculated using SynergyFinder 2.0 using the Bliss reference model (18). The *in vitro* combination experiments were full dose matrices: LB-208 at 0.5, 1 and 3 µM against cytarabine at 10, 20 and 50 nM in HL-60 and at 50, 100 and 200 nM in MonoMac-1, and against azacitidine at 0.2, 1 and 2 µM in both lines, each with the corresponding single-agent and vehicle arms. For both the in vitro and the in vivo analyses, effects are expressed as fractions of the control response, so that a value of 1 denotes complete inhibition and 0 no effect. Under Bliss independence the expected combined fractional effect of two agents is E(A+B) = E(A) + E(B) − E(A) × E(B), and the excess over Bliss additivism (EOB) is the difference between the observed combined effect and this expectation, expressed in percentage points: EOB = E(A+B)observed − E(A+B)expected. A positive value indicates a greater-than-independent effect, zero indicates additivity on the Bliss scale and a negative value indicates antagonism. In vitro, E is the fractional reduction in viable-cell frequency relative to vehicle at 48 h and EOB was computed for every pairwise dose combination of the matrix. In vivo, E is the tumor growth inhibition computed on the increment in tumor volume from the start of treatment, and EOB was computed at each measurement day.

### Clonogenicity assays

50,000 AML primary cells were treated at the indicated concentration for 18h and cultured in 1 mL of MethoCult H4435 Enriched (StemCell Technologies #04435). Colonies were screened based on morphology and cellularity on day 14.

### Semi-Quantitative Real Time PCR

Total RNA of cells was isolated using the Total RNA Purification Kit (Norgen Biotek) following the manufacturer’s recommendations. 1 µg RNA was subsequently reversely transcribed to cDNA using the qScript cDNA Synthesis Kit (Quanta Biosciences). Real-time PCRs were performed using the PowerUp SYBRGreen MasterMix (Applied Biosystems) and specific primers for *HTR1A* (Fw: 5’-TGTATCAGGTGCTCAACAAGTG-3’, Rv: 5’-GATGAACAGGTCGCAGGTTAC-3’), *HTR1B* (Fw: 5’-GGGTTCCTCAAGCCAACTTATC-3’, Rv: 5’-GCCAATAGCATAACCAGCAGT-3’), *DRD3* (Fw: 5’-AGAAGGCAACCCAAATGGTGG-3’, Rv: 5’-TGTCGTGGCACTGTAAAGCTC-3’), *DRD5* (Fw: 5’-GGGCAGTTCGCTCTATACCAG-3’, Rv: 5’-GGTCCAGATGATGAGTAGGGTC-3’), and *GUSB* (Fw: 5’-AAACGATTGCAGGGTTTCAC-3’, Rv: 5’-CAGTCATGAAATCGGCAAAA-3’).

The reaction and detection were done in a Step One Plus Real-Time PCR System (Applied Biosystems), and results were analyzed using the machine software. *GUSB* was used as the reference housekeeping gene. Results are presented as fold changes (2-ΔΔCt) normalized to *GUSB* expression. Only Ct values <35 were considered.

### Competition radioligand binding assay

Non-specific binding was determined in the presence of 5-hydroxytryptamine (5-HT1A, 5-HT2B, and 5-HT6), methysergide (5-HT2A), mianserin (5-HT2C), and clozapine (5-HT7). A range of concentrations of unlabeled test compounds was incubated with a fixed concentration of radioligand, and the percentage inhibition of radioligand binding was determined by measuring beta radioactivity in a microplate scintillation counter. Percentages of inhibition were calculated at 1 µM and 10 µM. Proper standard controls were used for each competition binding assay to validate the assay: 5-CT (5-HT1A), risperidone (5-HT2A and 5-HT2C), methysergide (5-HT2B), methiothepin (5-HT6 and 5-HT7). Inhibition constants (Ki) of test compounds for binding to HTR1B and HTR2A receptors were also estimated in membrane homogenates. In addition, LB-208 was profiled against a panel of 103 targets comprising G-protein-coupled receptors, ion channels, transporters, nuclear receptors, kinases and other enzymes, at a single concentration of 10 µM, and full concentration–response determinations were subsequently performed at the three strongest off-targets identified in that panel. Plasma protein binding of LB-208 was determined by equilibrium dialysis at 37 °C over 5 h in human, dog, mouse and rat plasma, with four replicates per species and quantification by LC-MS/MS.

### Statistical analysis

Statistical significance was determined using GraphPad Prism 9.3.1 by using statistical tests specified in figure legends. Error bars correspond to SEM, unless otherwise specified. All experiments were done at least 3 times in biological triplicates, unless otherwise specified in the figure legend.

### Ethics approval

All patients provided written informed consent in accordance with the Declaration of Helsinki, and the study was approved by the corresponding Ethics Committees (Ethics Committee Hospital Clínic de Barcelona, Ethics Committee Hospital Germans Trias i Pujol). Mouse experiments were performed at Altogen Labs (https://altogenlabs.com/). The pharmacokinetic and GLP repeat-dose toxicology studies were conducted at Eurofins Advinus under the approval of the testing facility’s institutional animal ethics committee.

## RESULTS

A medicinal chemistry program was conducted to design and synthesize new derivatives of the known HTR1B antagonist SB-216641 with increased antitumor activity. To identify those compounds with anti-leukemic activity in a functional primary screening, HL-60 and MonoMac-1 AML cells were treated with the 300 selected compounds for 72 h and cell viability was assessed by flow cytometry (Figure 1A). As described previously (1), surface expression of HTR1B is higher in MonoMac-1 than in HL-60; consequently, MonoMac-1 cells show greater sensitivity to HTR1B inhibition, whereas HL-60 cells are less sensitive (1). Three compounds were selected based on a differential sensitivity in MonoMac-1 vs. HL-60: LB-193, LB-208 and LB-214 (Figure 1B). These candidate compounds reduced AML cell viability in a dose-dependent manner (Figure 1C), with an EC50 in the low micromolar range (Figure 1D). Selectivity of LB-193, LB-208 and LB-214 for HTR1B was assessed using biochemical radioligand-binding assays, with all three compounds showing Ki values in the low nanomolar range at HTR1B (Figure 1E). Interestingly, none of the candidate compounds showed measurable binding to the highly homologous HTR2A receptor, in contrast to the commercially available HTR1B antagonist SB-224289, which binds HTR2A with an affinity comparable to that for HTR1B (Figure 1E). Selectivity across other relevant HTR subtypes (HTR1A, HTR2A, HTR2B, HTR2C, HTR6, and HTR7) was further assessed using biochemical radioligand-binding assays, in which displacement of receptor-specific radioligands was measured at increasing compound concentrations (Figure 1F). At a test concentration of 1 µM, LB-208 and LB-214 produced only 1–18% displacement across these receptors, whereas LB-193 showed greater binding to HTR2A and HTR2C, with 42% and 36% displacement, respectively. To characterize selectivity beyond the serotonin receptor family, LB-208 was profiled against a panel of 103 targets at 10 µM. Of these, 88 were inhibited by less than 50% and 80 by less than 25%, and the most completely inhibited target was HTR1B itself (103% inhibition of [3H]GR125743 binding) (Table S1). Concentration–response determinations at the three strongest off-targets identified in the panel gave Ki values of 28 nM at HTR1D, 210 nM at the serotonin transporter and 810 nM at the site-2 sodium channel, corresponding to margins of 3.5-, 27- and 103-fold over the HTR1B affinity (Table S2). LB-208 is therefore selective for HTR1B within the panel tested, with the explicit exception of HTR1D. HTR1B and HTR1D are the most closely related members of the family and are difficult to separate pharmacologically, and a contribution of HTR1D to the activity of LB-208 cannot be excluded on selectivity grounds; we further note that the HTR1D affinity was determined on the rat receptor with an agonist radioligand whereas HTR1B was determined on the human receptor with an antagonist radioligand, so the 3.5-fold ratio is a cross-species, cross-format comparison. These results support the further preclinical validation of the candidate compounds.

**Figure 1.**
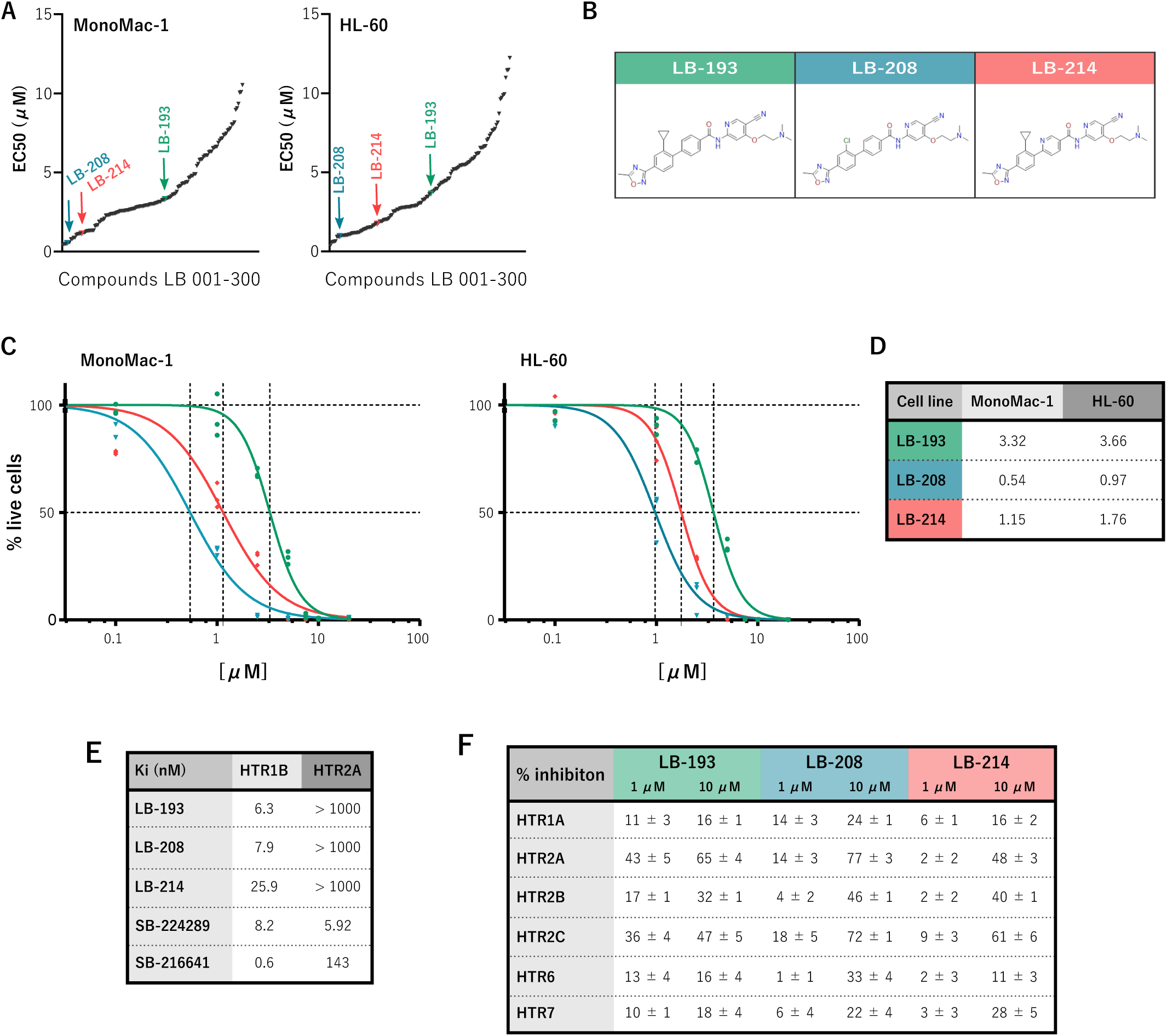
Identification of hit compounds. **A)** MonoMac-1 (left) and HL-60 (right) AML cells were treated with each of the 300 selected compounds for 72h and cell viability was assessed by flow cytometry. LB-193 (green), LB-208 (blue) and LB-214 (red) are indicated. **B**) Chemical structure of selected compounds (LB-193, LB-208, LB-214). MonoMac-1 and HL-60 AML cell lines were treated with increasing concentrations of LB-193, LB-208, and LB-214 for 48h. **C)** Cell viability was assessed and **D)** EC50 (µM) were calculated. **E**) Determination of Ki (nM) for LB-193, LB-208, LB-214, SB-224289, SB-216641, based on radiolabelling assay. **F**) Fraction of HTR receptors (HTR1A, HTR2A, HTR2B, HTR2C, HTR6, or HTR7) inhibited in the presence of LB-193, LB-208 and LB-214, based on a competition binding assay.

The HTR1B affinity of LB-208 (Ki 7.9 nM) and its antileukemic potency (EC50 in the low micromolar range) are determined in different matrices: competition binding on membrane preparations in protein-free buffer, and viability of living cells in medium containing 10% fetal bovine serum. LB-208 is highly bound to plasma protein, the unbound fraction determined by equilibrium dialysis being 0.19 ± 0.07% in human, 0.18 ± 0.02% in dog, 1.34 ± 0.48% in mouse and 2.01 ± 0.94% in rat plasma (Table S3). Scaling this binding to the protein content of the culture medium gives an unbound fraction in the assay of the order of 2–20%, so that the nominal EC50 corresponds to a free concentration of approximately 10–200 nM. To establish whether the residual offset is a property of LB-208 or of HTR1B blockade in these cells, LB-208 was compared with the reference antagonists under identical conditions (Figure S1). SB-216641 (Ki 0.6 nM) reduced viability with EC50 values of 4.2 µM in MonoMac-1 and 4.4 µM in HL-60, and SB-224289 (Ki 8.2 nM) gave 4.2 and 3.8 µM, offsets from their respective binding affinities of approximately 7000- and 500-fold, against 84- to 132-fold for LB-208. The HTR1A antagonist WAY-100135, included as a specificity control, produced no reduction in viability at concentrations up to 10 µM. The offset between HTR1B occupancy and loss of viability is therefore common to all three HTR1B antagonists tested and is smallest for LB-208.

To validate the antileukemic effect *in vivo*, adult NOD SCID immunodeficient mice were subcutaneously transplanted with HL-60 AML cells and treated daily with three different concentrations of LB-193 and LB-214 (5, 15 and 45 mg/kg, oral gavage) and the highest concentration of LB-208 (45 mg/kg, oral gavage) for 20 consecutive days. HL-60 was selected for the subcutaneous studies on three grounds: it is an established subcutaneous xenograft model, whereas MonoMac-1 is essentially unused in that setting; it carries markedly lower surface HTR1B than MonoMac-1 and is correspondingly less sensitive to LB-208, so that efficacy in this line provides a lower bound rather than a result flattered by a favorable model; and MonoMac-1 is appreciably less sensitive to cytarabine, so that a standard-of-care comparator arm at a clinically meaningful dose is only interpretable in HL-60. MonoMac-1 was nevertheless evaluated *in vivo* in a systemic model, described below. Cytarabine (Ara-C) at 25 mg/kg was chosen as the standard of care in this model, as cytarabine is the backbone in the treatment of AML (15). A dose-dependent decrease in tumor growth was observed in response to LB-193 and LB-214 (Figure 2A). Response to cytarabine and HTR1B antagonists was equivalent. Based on the reduced selectivity as an HTR1B antagonist (Figure 1F), together with reduced *in vivo* efficacy, LB-193 was discarded for subsequent validation. The main clinical challenge in AML management is the high frequency of relapse and refractory episodes, both attributed to the persistence of chemotherapy-resistant cancer stem cells (19). Recently, quantification of the leukemic progenitor cell (LPC) compartment via clonogenicity assay has been demonstrated as an independent prognostic factor in multivariable analyses (including clinical guidelines of risk stratification), becoming a reliable measure of functional AML stemness (20). All primary AML samples were obtained at diagnosis, before any antileukemic treatment, so *ex vivo* sensitivity is not influenced by prior therapy (Table 1). Treatment with LB-208 markedly reduced the clonogenic capacity of primary AML patient samples, indicating that HTR1B inhibition impacts the clonogenic leukemic progenitor compartment (Figure 2B). The anti-leukemic effect is observed both in peripheral and bone marrow leukemic cells, although bone marrow-derived AML cells were more sensitive to HTR1B antagonists, suggesting that the most primitive fraction is more dependent on HTR1B-mediated signaling, in concordance with the higher LPC frequency in this compartment. In contrast to LB-208, LB-214 reduced the clonogenic capacity of bone marrow-derived AML cells but spared peripheral blood-derived AML cells (Figure 2B).

**Figure 2.**
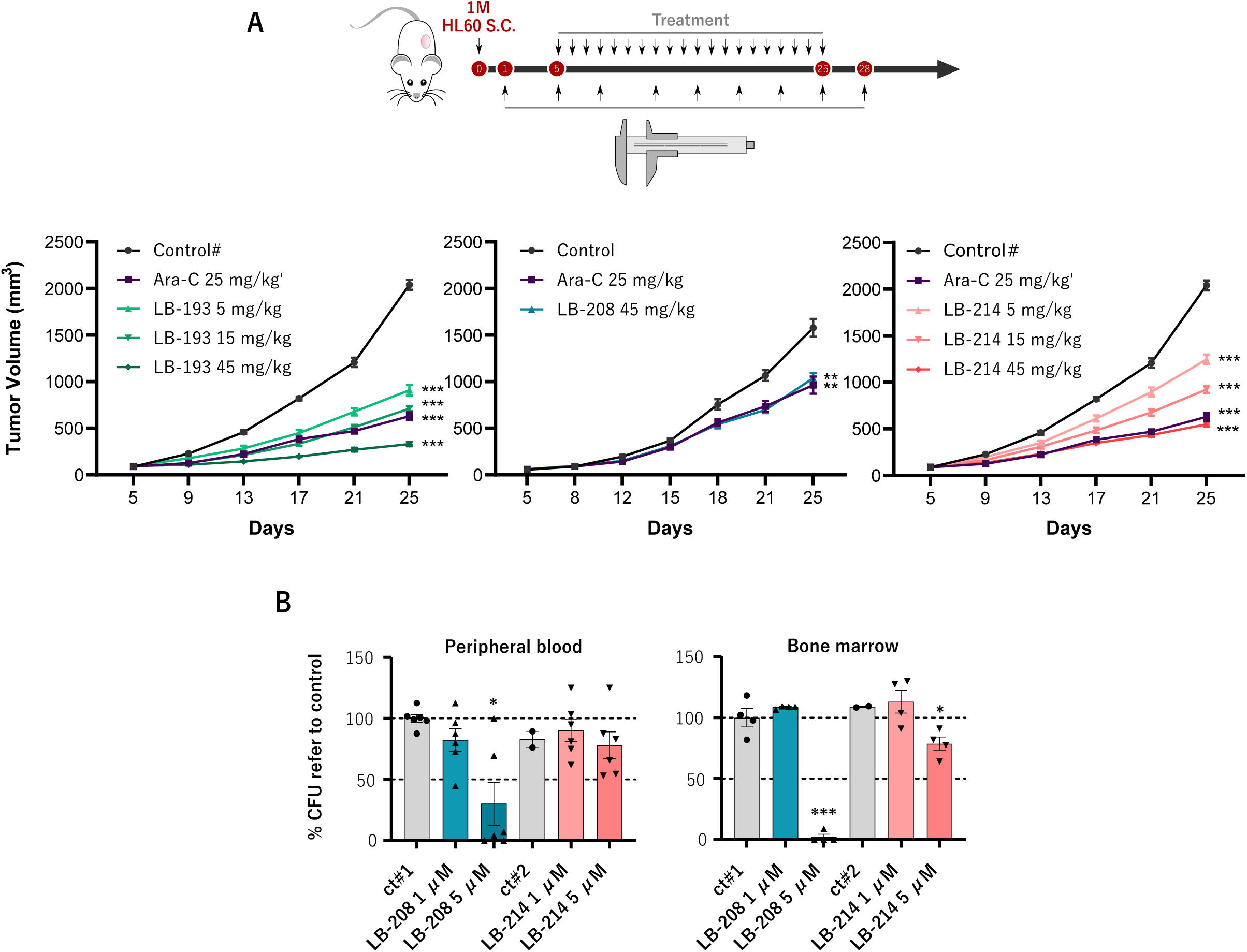
Anti-leukemic activity of hit compounds. **A)** Conditioned immunodeficient NOD/SCID mice were subcutaneously transplanted with 1 million HL-60 AML cells and left untreated for 5 days until the tumor volume reached 50-150 mm^3^. Mice were treated for 20 consecutive days with LB-193, LB-208, LB-214 and Ara-C (cytarabine), at the indicated dose. Tumor volume is represented. ** p<0.005, *** p<0.001 in two-way ANOVA test, error bars represent SEM. **B)** AML patient samples were treated with LB-208 and LB-214 at the indicated concentrations for 18 hours, and clonogenicity was determined by CFU assay. ** p<0.005, *** p<0.001 in Kruskal-Wallis’ test. Each point corresponds to an independent experiment.

To decipher the signaling pathway responsible for the specific antileukemic effect of LB-208, MonoMac-1 AML cells ectopically expressing HTR1B and their parental counterparts were treated, and the EC50 was calculated. Overexpression of HTR1B resulted in an increase in sensitivity to LB-208 (EC50 HTR1B-MonoMac-1 = 1.08 vs. EC50 MonoMac-1 = 3.29 µM, p<0.005), a 2.1-fold increase in surface receptor was accompanied by a 3.1-fold reduction in EC50 in the same parental background (Figure 3A). A representative AML cell line panel was also interrogated for the HTR1B surface expression and the sensitivity to LB-208: Molm-13 (monocytic AML, FLT3-ITD, KMT2A-MLLT3, monoblast-like phenotype), MonoMac-1 (monocytic AML, KMT2A-MLLT3, TP53 mutation, mature monocytic phenotype), SKM-1 (secondary AML transformed from MDS, TP53 mutation, ASXL1 mutation, KRAS mutation, EZH2 mutation), HL-60 (AML with maturation, myeloblastic phenotype), KG-1 (AML without maturation, FGFR1OP2-FGFR1, NRAS mutation, TP53 mutation, CD34+ progenitor-like AML), Kasumi-1 (Core Binding Factor -CBF- AML, RUNX1-RUNX1T1, KIT N822K mutation, CD34+ immature phenotype), and U-937 (monocytic AML, PICALM-MLLT10, PTEN mutation, TP53 mutation, pro-monocytic phenotype). In line, there is an inverse correlation between HTR1B expression and LB-208 sensitivity: the higher the expression of HTR1B, the higher the sensitivity to its inhibition (Pearson r = −0.81, R² = 0.658, p = 0.0145, n = 8) (Figure 3B). The individual surface HTR1B values and the corresponding LB-208 EC50 are specified in Table S4. HTR1A, HTR1B, DRD3 and DRD5 transcripts were also quantified by RT-qPCR relative to GUSB in MonoMac-1, HL-60 and KG-1 (Figure S2). HTR1B transcript was detectable in all three lines but of very low abundance (0.13–0.25% of GUSB), varied only about two-fold across the three lines while surface receptor varied about twelve-fold, and did not predict LB-208 sensitivity; surface protein was therefore used as the expression readout throughout this study, since the receptor accessible to an extracellularly applied antagonist is the one present at the plasma membrane. Surface HTR1B was also determined in four of the seven primary AML samples, which spanned a wide range of positivity (#63, 98.4%; #98, 80.1%; #153, 53.75%; #152, 15%; Table 1). Phenotyping was limited by the amount of viable primary material remaining after the functional assays, which was insufficient in the other three samples. These four determinations therefore document the range of HTR1B expression present in the cohort.

**Figure 3.**
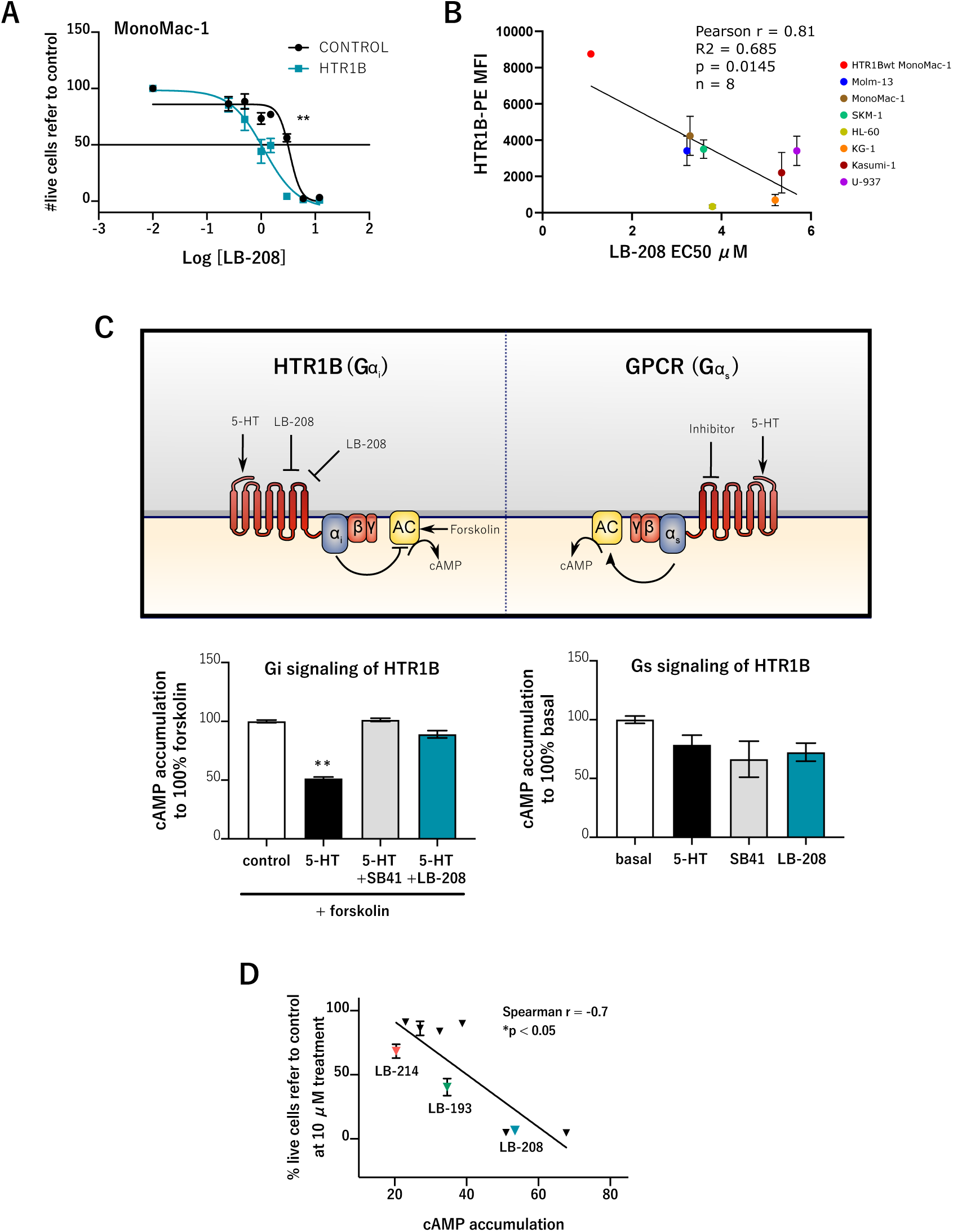
LB-208 modulates cAMP-mediated signaling. Empty plasmid-control (black) and HTR1-B(blue)-transduced MonoMac-1 AML cells were treated for 48h with different concentrations of LB-208. **A)** Frequency of live cells is represented. **B**) Correlation between HTR1B surface expression (MFI) and LB-208 EC50 in different AML cell lines (Molm-13, MonoMac-1, SKM-1, HL-60, KG-1, Kasumi-1, U-937) is presented. Pearson r = −0.81, R² = 0.658, p = 0.0145, n = 8.; the 8 determinations comprise the 7 parental lines listed above together with HTR1B-transduced MonoMac-1. **C**) cAMP-mediated signaling in Gai (HTR1B, left) *vs.* Gas (right)-coupled receptors. HTR1B-overexpressing MonoMac-1 AML cells were treated with forskolin, together with 5-HT, SB-216641 (SB41), LB-208, LB-214 or a combination of them. Concentration of cAMP was determined in a competitive colorimetric assay. **D**) Correlation between cAMP accumulation in response to treatment with HTR1B antagonists and the frequency of live cells at 10 µM in MonoMac-1, across nine compounds of the same medicinal chemistry program (LB-019, LB-030, LB-032, LB-054, LB-193, LB-208, LB-214, LB-238 and LB-243). The correlation is negative: Spearman ρ = −0.70, p = 0.036, n = 9; Pearson r = −0.83, R² = 0.70, p = 0.005. * p<0.05, ** p<0.005 in Kruskal-Wallis’ test.

The canonical signaling of HTR1B is mediated by G i protein, reducing the accumulation of cAMP when activated. The presence of LB-208 inhibited the cAMP reduction induced by 5-HT ligand binding, like the effect of SB-216641 (Figure 3C and Figure S3A). Critically, LB-208 alone, in the absence of forskolin, did not change cAMP levels (Figure 3C); had the compound been antagonizing a Gαs-coupled receptor such as an HTR2 subtype, cAMP would have fallen. The sign of the cAMP response therefore identifies the engaged receptor as Gαi-coupled and excludes the Gαs-coupled alternatives. Across nine compounds of the same medicinal chemistry program (LB-019, LB-030, LB-032, LB-054, LB-193, LB-208, LB-214, LB-238 and LB-243), the more a compound restored cAMP, the fewer cells remained viable at 10 µM (Spearman ρ = −0.70, p = 0.036, n = 9; Pearson r = −0.83, R² = 0.70, p = 0.005) (Figure 3D and S3B). This structure–activity relationship is difficult to reconcile with an off-target mechanism, since nine structurally related molecules would have to vary in their off-target activity in proportion to their effect on HTR1B signaling. Collectively, these findings indicate that LB-208 modulates cAMP-dependent signaling. These observations place cAMP downstream of HTR1B engagement and show that the capacity to modulate it tracks antileukemic potency across a compound series.

AML is a highly heterogeneous disease that is conventionally treated with a combination of chemotherapy (cytarabine and anthracycline). Combination therapy aims to overcome and prevent cancer resistance, which is the main clinical challenge faced in AML. Inhibition of HTR1B showed an anti-leukemic synergistic effect when combined with cytarabine (1). In concordance, co-treatment with LB-208 and cytarabine presented a positive Bliss score, indicating a mathematically calculated synergistic effect in the majority of combinations assayed (Figure 4A). The complete dose matrices, with the Bliss score of every pairwise combination, are provided in Figure S4. The synergic effect was also observed with other chemotherapeutic agents, such as azacitidine (hypomethylating agent) (Figure S5A) and sorafenib (pan kinase inhibitor) (Figure S5B). Interestingly, in AML-bearing immunodeficient mice treated with 45 mg/kg LB-208 or 25 mg/kg cytarabine a similar reduction in tumor burden was observed. The combination of both drugs produced greater tumor growth inhibition than either agent alone (Figure 4B and Table S5). Quantified on the increment in tumor volume from the start of treatment, tumor growth inhibition at day 28 was 40.4% for LB-208, 41.6% for cytarabine and 74.7% for the combination, against a Bliss-independence expectation of 65.2%, an excess over Bliss additivism of 9.5 percentage points (Table S5). A two-way ANOVA on log tumor growth gave highly significant main effects for both agents (p < 0.0001 each) and a positive interaction term that reached nominal significance on the growth increment (F = 4.60, p = 0.048) but not on final tumor volume (F = 3.80, p = 0.069). The combination is therefore at least additive *in vivo*, with a modest positive interaction. Although a modest reduction in body weight was observed, it remained within predefined tolerability limits; body weight monitoring in an efficacy study provides only limited safety information, and the toxicological profile of LB-208 is addressed by the dedicated repeat-dose studies discussed below.

**Figure 4.**
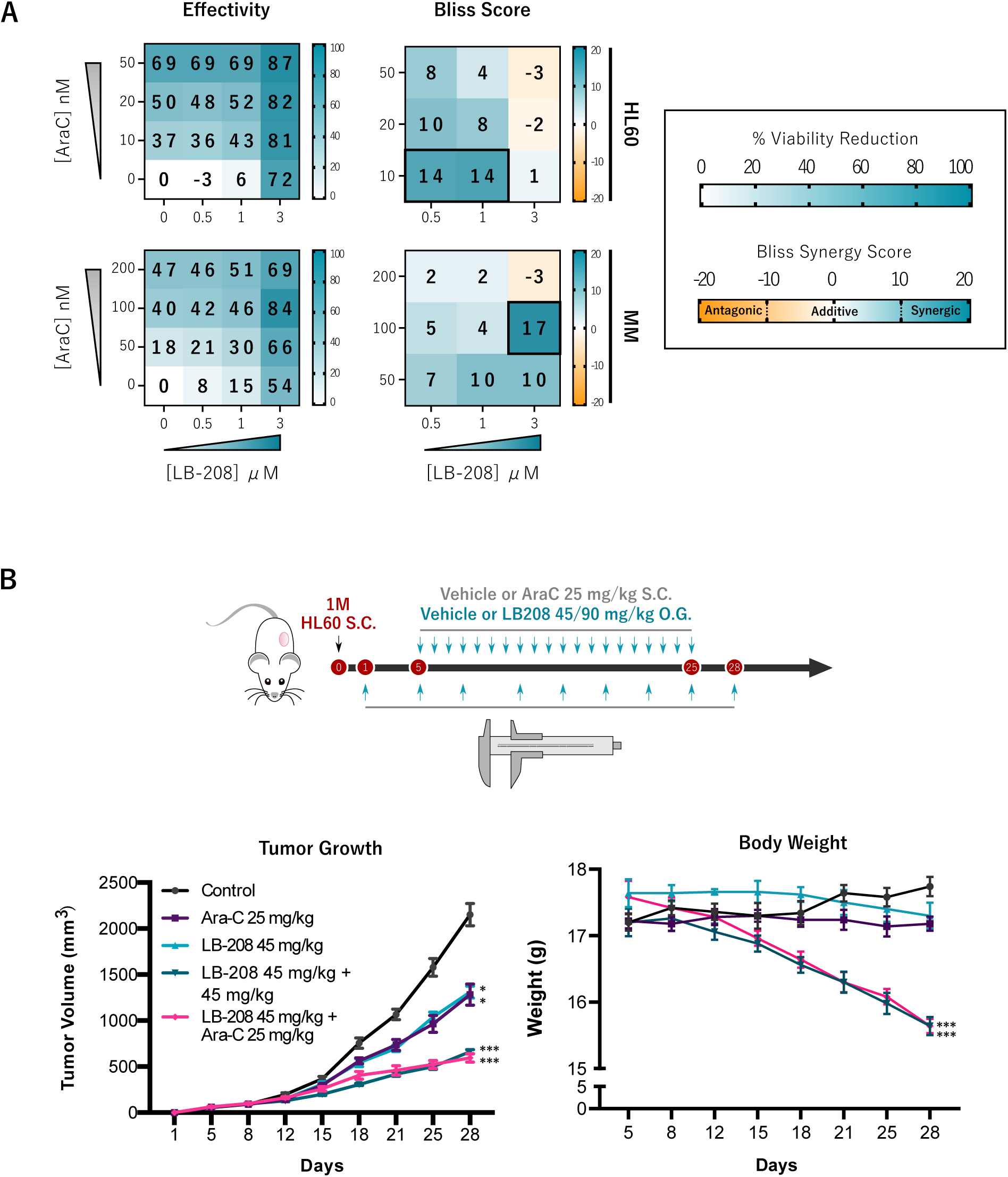
LB-208 synergizes with cytarabine in vitro and is at least additive *in vivo*. **A)** HL-60 and MonoMac-1 cells were treated with different concentrations of LB-208 and cytarabine, viability was analyzed 48h after by flow cytometry (Frequency of reduction in viability) and synergism was calculated (Bliss scores). **B**) Immunodeficient NOD/SCID mice were subcutaneously transplanted with 1 million HL-60 cells, left untreated for 5 days until the tumor volume reached 50-150 mm^3^ and then treated with LB-208, cytarabine (Ara-C), or a combination for 20 consecutive days (5 animals per group). Tumor volume and mouse weight is represented. * p<0.05, *** p<0.001 in two-way ANOVA test. The control, Ara-C 25 mg/kg and LB-208 45 mg/kg are the same as shown in figure 2A.

Because the subcutaneous model does not reproduce the compartments in which AML resides, MonoMac-1 cells stably expressing luciferase were injected intravenously into busulfan-conditioned NSG mice and systemic leukemic burden was followed by bioluminescence imaging (Figure S6). In this pilot study, three animals per arm received LB-208 at 45 mg/kg by oral gavage from day 5 to day 9, with vehicle run in parallel; engraftment was uniform and progressive in every animal, total photon flux rising approximately 30-fold over the observation window. Systemic expansion was slower in LB-208-treated animals throughout: flux rose 3.0-fold between days 5 and 8, while treatment was ongoing, against 6.1-fold in vehicle-treated animals, and 21.3-fold against 39.1-fold between days 5 and 12 (p = 0.13). None of these differences reached statistical significance at this sample size. LB-208 was well tolerated, treated animals gaining weight over the observation period while vehicle-treated animals lost weight as leukemic burden rose.

To estimate the therapeutic window of LB-208, mature mononuclear cells from healthy-donor buffy coats and AML cells were treated in parallel under identical conditions (Figure 5). The EC50 of LB-208 was 0.79 µM in AML cells and 5.47 µM in healthy mononuclear cells (p = 0.0001), corresponding to a therapeutic index of approximately 6.9. At 1 µM, close to the EC50 in AML cells, the viability of healthy mononuclear cells was 97.8 ± 4.9% of vehicle while AML viability was reduced to 40.6 ± 11.2%. The analogue LB-214 behaved comparably, with EC50 values of 1.51 and 17.18 µM and an index of approximately 11. Further, the pharmacokinetics of LB-208 were characterized in female NOD-SCID mice after a single oral gavage dose of 15 or 45 mg/kg, using the vehicle and the doses employed in the efficacy studies reported here (Figure S7). At 45 mg/kg, plasma concentrations rose within 15 minutes and were sustained, with a C_max_ of 364 ng/mL (0.72 µM) at 6 hours, an AUC_last_ of 5050 h·ng/mL and a mean residence time of 7.5 hours; concentrations remained above 250 ng/mL from 1 to 8 hours and were still measurable at 24 hours (51 ng/mL). At 15 mg/kg, C_max_ was 60.3 ng/mL (0.12 µM) and AUC_last_ 189 h·ng/mL, so exposure increased proportionally over this dose range.

**Figure 5.**
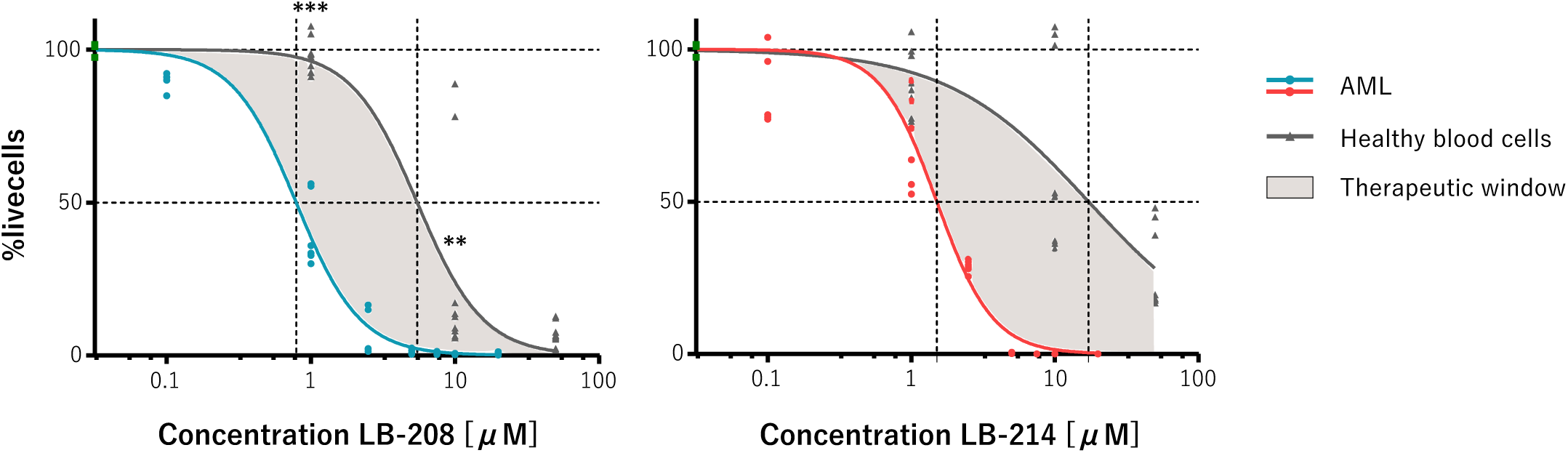
LB-208 and LB-214 therapeutic target. AML cells (MonoMac-1 and HL-60) and mononuclear cells isolated from healthy-donor buffy coats were treated in parallel under identical conditions for 48 h with LB-208 (left) or LB-214 (right), and viability was determined by flow cytometry. Each symbol is an independent determination, expressed as a percentage of the vehicle control; coloured circles, AML cells; grey triangles, healthy blood cells. Curves are four-parameter logistic fits to the pooled data, the vertical dashed lines mark the EC50 of each fitted curve, and the shaded area between the two curves represents the therapeutic window. Healthy blood cells were tested at 0.01, 1, 10 and 50 µM. *** p<0.001 and ** p<0.005, Mann–Whitney test.

The nonclinical safety profile of LB-208 was characterized in two GLP repeat-dose studies. In Beagle dogs given 100, 200 or 300 mg/kg/day for 28 days with a 14-day recovery period, there were no test-item-related changes in any hematology parameter in either sex, and bone marrow sampled from femur and sternum was histopathologically unremarkable; test-item-related microscopic findings were confined to liver and kidney, and the highest non-severely toxic dose was 100 mg/kg/day. Formal neurological examination revealed no abnormalities in any treated group at the end of either the treatment or the recovery period, and clinical signs were gastrointestinal (poorly formed or watery faeces, emesis) across dose levels. In Sprague-Dawley rats dosed for 7 days at 100, 300 or 600 mg/kg/day, the no-observed-adverse-effect level was 100 mg/kg/day; reduced reticulocyte counts with correspondingly reduced cellularity of bone marrow, spleen and thymus were observed in males at 300 mg/kg/day and above, three-fold above the no-observed-adverse-effect level and at doses that also produced overt systemic toxicity. In both species the dose-limiting findings were hepatic and renal rather than hematopoietic (Table S6).

Both serotonin and HTR1B play a crucial role in cancer progression (21,22). HTR1B is upregulated in several tumors besides leukemia (1,16), such as breast cancer, gastrointestinal tract malignancies, colon cancer, bladder cancer, lung cancer, among others (1,16,23,24). Thus, the cytotoxic effect of HTR1B inhibition was studied in the NCI-60 panel (25), a well-described pan-cancer cell panel, as an explorative study. As shown in Figure S8A, breast, colon, lung, kidney and ovary cancer cells were sensitive to the treatment with 5 μM LB-208. Consistent with the results obtained in AML cells, the cytotoxic effect of LB-214 treatment was lower than that of LB-208. As positive controls, the commercially available HTR1B antagonists SB-224289 (SB9) and SB-216641 (SB41) were tested and the reduction in viability was inconsistent. Although skin cancer cells were resistant to both LB-208 and LB-214, both SB-224289 and SB-216641 severely reduced cell viability in this cancer type, which suggests that a certain promiscuity is observed in the latter. All hematologic neoplasms tested showed reduced viability in response to HTR1B antagonists (Figure S8B). Taken together, these single-concentration data indicate that the antineoplastic activity of LB-208 is not restricted to AML and raise the hypothesis that HTR1B may be relevant as a target in other tumour types.

## DISCUSSION

Although several targeted therapies have been approved in the last few years for AML, the treatment backbone still consists in a combination of cytarabine and an anthracycline. Since 2017, several new drugs or combinations have been approved, with promising results in limited clinical trials. However, there is still no consensus on how to integrate these agents into treatment algorithms and the actual relevance in real-world settings. Balancing efficacy and toxicity, together with selecting the optimal regimen, remains challenging. High relapse and mortality rate, unmanageable toxicity, low tolerability, and persistent drug resistance are the main unmet needs that must be addressed (26–28).

Classic neurotransmitters such as dopamine (29) and serotonin (1) have emerging importance in cancer biology, both as biomarkers and as therapeutic targets. HTRs or their downstream effectors can function as oncogenes to stimulate signaling pathways active in tumor cells (30) and to drive cancer stem cell self-renewal (31). Consistently, LB-208 reduced the viability of cell lines derived from several solid tumor types in the NCI-60 panel in a pilot study. The serotonergic system has also been implicated in the immune system at different levels. HTR1B is expressed in granulocytes, macrophages, dendritic cells, and T cells (32), and modulates both innate and adaptive immune responses. Contradictory roles of serotonin have been reported regarding the regulation of functions of different immune cells. Nonetheless, most studies support a role for serotonin in enhancing their anti-inflammatory functions, as evident from the rise in anti-inflammatory cytokine secretion by some innate immune cells. This suggests that serotonin may have a pro-tumorigenic effect by enhancing tumor immune evasion via the generation of an anti-inflammatory microenvironment (33). Thus, inhibition of HTR-mediated signaling might display cis (directly in tumor cells) and trans (modulation of the immune response) effects. Experimental models to evaluate tumor immune response present significant discrepancies from clinical realities, limiting the translation of research findings into clinical settings and highlighting the need to improve preclinical models and to generate clinical data.

The bone marrow microenvironment plays a critical role in AML by providing a protective niche to support leukemic stem cell survival. AML-secreted kynurenine (Kyn) activates HTR1B in osteoblasts, inducing a chemoattractant, pro-inflammatory signature that exerts protective signals of an elusive nature. Genetic and pharmacological inhibition of kynurenine-HTR1B interaction between AML cells and osteoblasts severely impairs AML proliferation and colonization in bones (2). Accordingly, selective inhibition of HTR1B may render the niche hostile to tumor cells by enhancing the anti-tumor immune response elicited by osteoblasts.

Serotonin contributes to the regulation of normal hematopoietic stem and progenitor cells (34,35), so hematological tolerability is a legitimate concern for an HTR1B antagonist. The repeat-dose toxicology reported here indicates that hematopoiesis was not the dose-limiting target organ in either species, and hematological effects appeared only at exposures that also produced overt systemic toxicity. This is consistent with HTR1B itself being dispensable for normal hematopoiesis, since HTR1B-null mice are viable (3) and pharmacological HTR1B blockade leaves the colony output and serial engraftment of normal cord blood progenitors unaffected (1), albeit with tool compounds rather than LB-208.

AML treatment is shifting from standardized chemotherapy to personalized approaches guided by molecular profiles and targeted therapies. However, significant side effects remain common, and few reliable biomarkers are available. Selective small bioactive molecules, such as LB-208, may help to balance efficacy and tolerability (Figure 6). We have previously described HTR1B to be a valuable prognostic biomarker (1,16). The preclinical evidence demonstrating the key role of HTR1B in the physiopathology of AML, together with oral systemic exposure in the active range in the efficacy model and tolerability on repeated dosing in two species, supports further clinical evaluation of LB-208 in AML.

**Figure 6.**
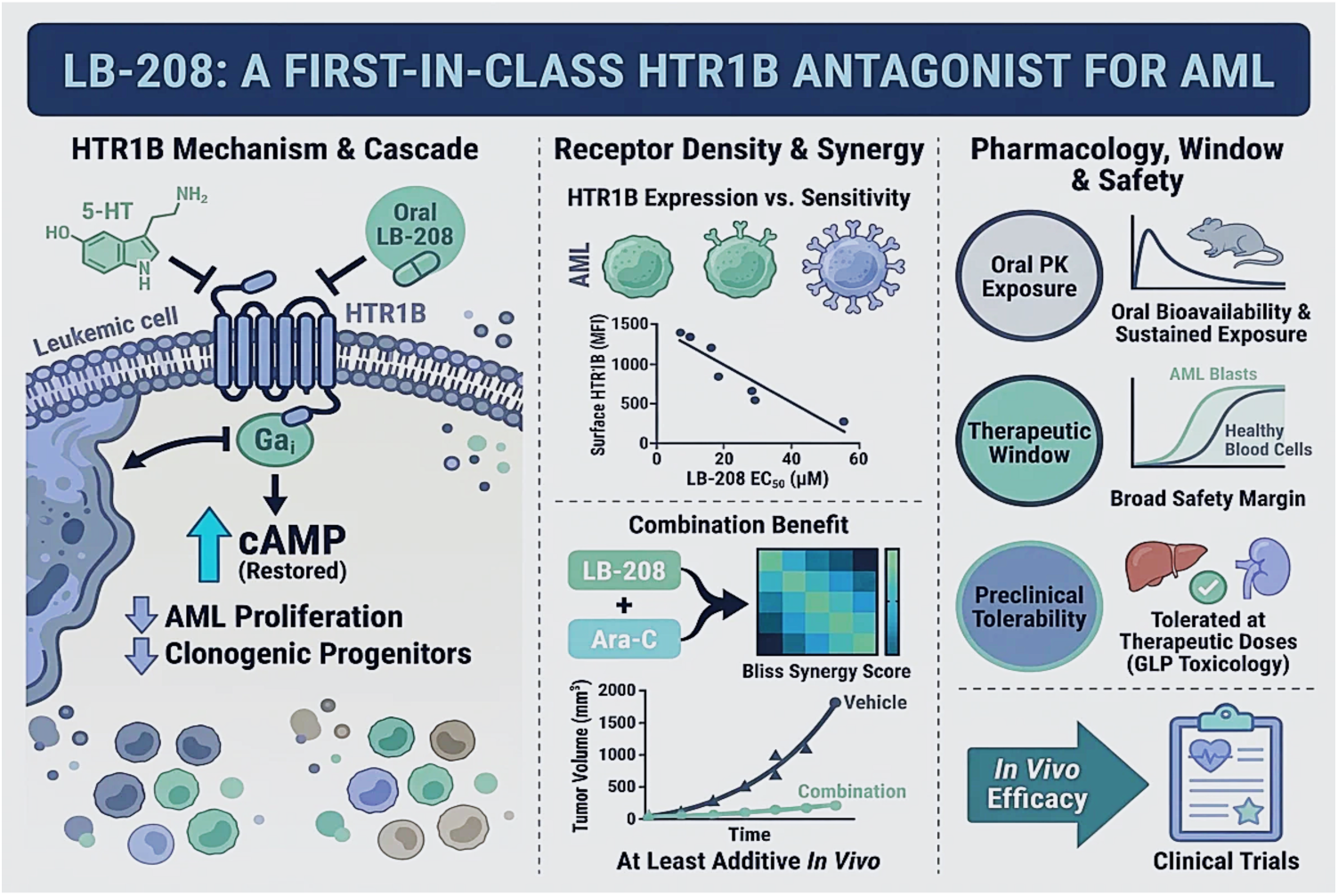
LB-208 mechanism of action. LB-208 is a first-in-class HTR1B antagonist for acute myeloid leukemia that restores intracellular cAMP, reduces leukemic progenitor clonogenicity, shows favorable combination activity with cytarabine, and demonstrates in vivo antileukemic efficacy alongside systemic exposure and tolerability in preclinical studies.

## ACKNOWLEDGEMENTS

We would like to thank all members of the Risueño laboratory (IJC) and AOP Health team for helpful discussions.

## DISCLOSURE STATEMENTS

### Ethics statement

The study was approved by the corresponding Ethics Committees (Ethics Committee Hospital Clínic de Barcelona, Ethics Committee Hospital Germans Trias i Pujol). Animal experimentation was done at Altogen Labs, CMCiB and Eurofins, upon obtaining all the required approvals. No informed consent was needed. No study/trial was registered.

### Data Availability statement

The datasets used and/or analyzed during the current study are available from the corresponding author on reasonable request.

## AUTHORS CONTRIBUTION

JMC, LCD, JMCM: Acquisition and analysis of data, conception of figures. ABM, LCC, JDM: Acquisition of data. FS: Conceptualization and discussion. JC, JC: Synthesis and characterization of chemical molecules. CK: conceptualization and discussion. LRA: Funding acquisition and discussion. RMR: Conceptualization, analysis of data, funding acquisition, project management, supervision, writing. All authors reviewed and approved the final manuscript.

## ABBREVIATIONS

5-CT: 5-carboxamidotryptamine
5-HT: 5-hydroxytryptamine; serotonin
7-AAD: 7-aminoactinomycin D
AML: acute myeloid leukemia
ANOVA: analysis of variance
Ara-C: cytarabine
ATCC: American Type Culture Collection
AUClast: area under the plasma concentration-time curve to the last quantifiable time point
BSiT: Banc de Sang i Teixits
cAMP: cyclic adenosine monophosphate
CBF: core binding factor
CFU: colony-forming unit
Cmax: maximum observed plasma concentration
DMSO: dimethyl sulfoxide
EC50: half-maximal effective concentration
EOB: excess over Bliss additivism
FBS: fetal bovine serum
GLP: good laboratory practice
HEPES: 4-(2-hydroxyethyl)-1-piperazineethanesulfonic acid
HTR: 5-hydroxytryptamine (serotonin) receptor
ICH: International Council for Harmonisation of Technical Requirements for Pharmaceuticals for Human Use
IP: intraperitoneal
Ki: inhibition constant
LC-MS/MS: liquid chromatography-tandem mass spectrometry
LPC: leukemic progenitor cell
LSC: leukemic stem cell
MDS: myelodysplastic syndrome
MFI: median fluorescence intensity
MNC: mononuclear cell
MRTlast: mean residence time to the last quantifiable time point
NCI-60: National Cancer Institute 60 human tumor cell line panel
NMP: N-methyl-2-pyrrolidone
NOD/SCID: non-obese diabetic/severe combined immunodeficiency
NSG: NOD scid gamma
OG: oral gavage
PBS: phosphate-buffered saline
PEG-400: polyethylene glycol 400
PI3K: phosphoinositide 3-kinase
PK: pharmacokinetics
RT-qPCR: reverse transcription quantitative polymerase chain reaction
SEM: standard error of the mean
SSC: side scatter
TGI: tumor growth inhibition
Tmax: time to maximum plasma concentration.

## SUPPORTING INFORMATION

**Table S1. Off-target profile of LB-208 across a 103-target screening panel.**

LB-208 was tested at a single concentration of 10 µM against 103 targets comprising G-protein-coupled receptors, ion channels, transporters, nuclear receptors, kinases and other enzymes (Eurofins Cerep). Percentage inhibition of control specific binding is reported for each target. Within the serotonin receptor family, the values were HTR1B 103%, HTR1D 93%, HTR2A 88%, serotonin transporter 86%, HTR2B 66%, HTR2C 61%, HTR6 43%, HTR4e 34%, HTR1A 7%, HTR3 5% and HTR7 0%; HTR1E, HTR1F and HTR5A are not represented in the panel.

**Table S2. Concentration–response determinations at the three strongest off-targets of LB-208.**

Competition radioligand binding, duplicate determinations at five concentrations. Reference compounds run concurrently returned affinities in agreement with historical values (serotonin at HTR1D, Ki 0.81 nM; imipramine at the serotonin transporter, Ki 1.5 nM; veratridine at the site-2 sodium channel, Ki 4.4 µM).

**Table S3. Plasma protein binding of LB-208.**

Equilibrium dialysis at 37 °C for 5 h, four replicates per species, quantification by LC-MS/MS (Eurofins Advinus study N5419). LB-208 was stable in all four plasmas over the incubation and the diclofenac control agreed with historical values.

**Table S4. HTR1B expression in the AML cell line panel correlates with LB-208 sensitivity**

**Table S5. Quantitative interaction analysis of LB-208 and cytarabine in the subcutaneous HL-60 model.**

Tumor growth inhibition (TGI) computed on the increment in tumor volume from the start of treatment; Bliss expectation and excess over Bliss additivism (EOB). Five animals per group.

**Table S6. Toxicological findings**

**Figure S1. Antileukemic activity of LB-208 and of the reference HTR1B antagonists under identical conditions.**

MonoMac-1 and HL-60 cells were treated for 48 h with LB-208, LB-193, LB-214, SB-216641, SB-224289 or the HTR1A antagonist WAY-100135, and viability was measured by flow cytometry. The reference compounds were tested at four concentrations (1, 5 and 10 µM). * p<0.05; ** p<0.01; *** p<0.005; **** p<0.001

**Figure S2. HTR1A, HTR1B, DRD3 and DRD5 transcript levels in AML cell lines.**

Total RNA from MonoMac-1, HL-60 and KG-1 was reverse transcribed and transcripts quantified by SYBR-Green real-time PCR relative to GUSB. Only Ct values below 35 were considered; DRD3 and DRD5 were at or below the limit of detection and serve as specificity controls for the primer panel.

**Figure S3. LB-208 modulates cAMP-mediated signaling. A)** cAMP accumulation in HTR1B-overexpressing MonoMac-1 AML cells upon treatment with 5-HT, LB-208 or LB-214, in the presence of forskolin. **B)** cAMP accumulation in the same condition upon treatment with different HTR1B antagonists. * p<0.05, ** p<0.005, p<0.001 in Holm-Sidak’s multiple comparisons’ test.

**Figure S4. Synergism of LB-208 and cytarabine in vitro.**

**A)** MonoMac-1 and **B)** HL-60 AML cells were treated with different concentrations of LB-208 and cytarabine, viability was analyzed 48h after by flow cytometry (Frequency of reduction in viability, left) and synergism was calculated (Bliss synergy scores, right).

**Figure S5. Synergism of LB-208 and Azacytidine and Sorafenib**

HL60 and MonoMac-1 AML cells were treated with **A)** azacytidine (Aza) or **B)** sorafenib (Sora) in the presence of LB-208 at different concentrations, for 48h. Cell viability was measured by flow cytometry. Effectivity (frequency of reduction in cell viability) and synergism (Bliss score) of each pairwise combination is represented.

**Figure S6. LB-208 antileukemic effect in an orthotopic MonoMac-1 xenograft pilot study.**

Busufan-conditioned NSG mice were transplanted with 1 x 10^6^ luciferase-expressing (luc+) MonoMac-1 cells intravenously, and leukemic burden was followed by bioluminescence imaging on days 5, 8, 10 and 12. LB-208 was given at 45 mg/kg by oral gavage from day 5 to day 9. n = 3. Representative bioluminescence imaging of vehicle-control and 45 mg/kg LB-208 treated group at day 12 (left) and quantification of the leukemic burden (total bioluminescent signal intensity, photons/s) over time (right). Data points represent mean and bars SEM. *** p < 0.005 (2-way ANOVA).

**Figure S7. Pharmacokinetic profile of LB-208 in female NOD-SCID mice in plasma.**

NOD-SCID female mice were treated once 15 and 45 mg/kg LB-208, by oral gavage. n = 3. **A)** Plasma concentrations over 24 h following a single oral dose are represented. **B)** A summary of the non-compartmental pharmacokinetic (PK) parameters for both 15 mg/kg (group 1) and 45 mg/kg (group 2) LB-208 treated mice: maximum observed plasma concentration (C_max_), time to maximum concentration (T_max_), area under the plasma concentration-time curve to the last quantifiable time point (AUC_last_) and mean residence time to the last time point (MRT_last_) is represented as mean values.

**Figure S8. LB compounds are effective in a pan-cancer cell line panel.**

NCI-60 cell lines were treated with vehicle control (DMSO), 5 µM SB-224289 (SB9), 5 µM SB-216641 (SB41), 5 µM LB-208 (LB208), or 5 µM LB-214 (LB214) and viability was assessed 48h after, by flow cytometry. Frequency of live cells, referred to vehicle control, is indicated, in **A)** solid tumor models and **B)** hematologic neoplasms.

