## Supplementary material for "A first-in-class HTR1B antagonist LB-208 for Acute Myeloid Leukemia": Figure S1

**A**

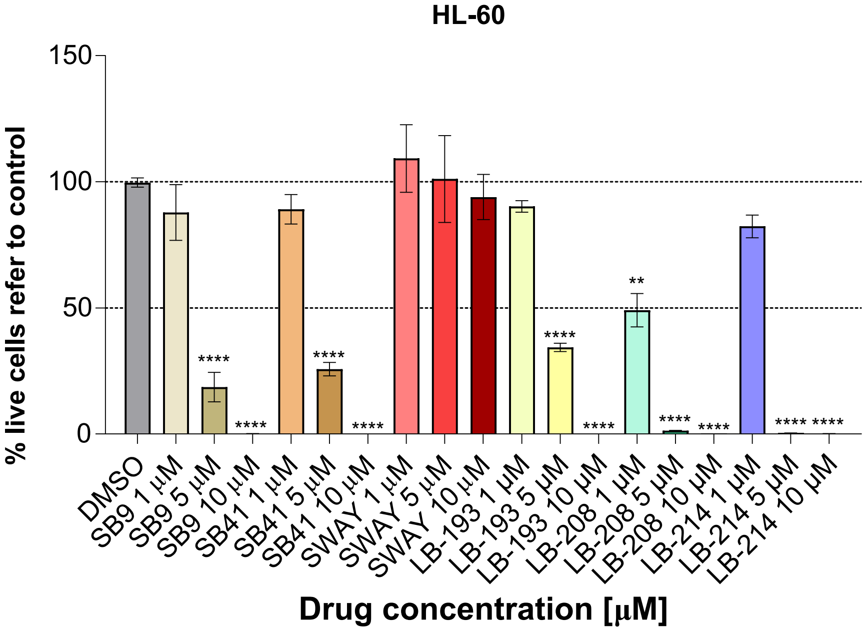


**B**

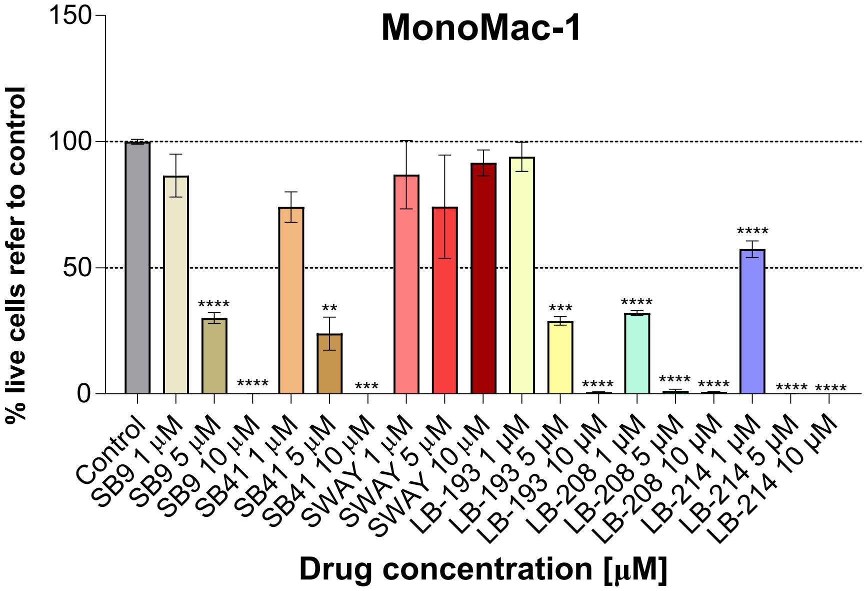


MonoMac-1 and HL-60 cells were treated for 48 h with LB -208, LB-193, LB-214, SB-216641, SB-224289 or the HTR1A antagonist WAY-100135, and viability was measured by flow cytometry. The reference compounds were tested at four concentrations (1, 5 and 10 µM). * $p<0.05$; ** $p<0.01$; *** $p<0.005$; **** $p<0.001$
