## Supplementary material for "A first-in-class HTR1B antagonist LB-208 for Acute Myeloid Leukemia": Figure S2

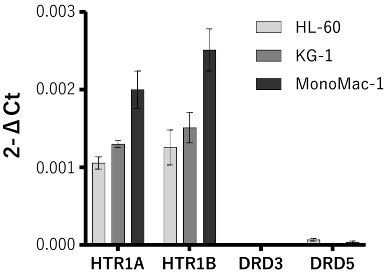


Total RNA from MonoMac -1, HL-60 and KG-1 was reverse transcribed and transcripts quantified by SYBR -Green real-time PCR relative to GUSB. Only Ct values below 35 were considered; DRD3 and DRD5 were at or below the limit of detection and serve as specificity controls for the primer panel.
