## Supplementary material for "A first-in-class HTR1B antagonist LB-208 for Acute Myeloid Leukemia": Figure S3

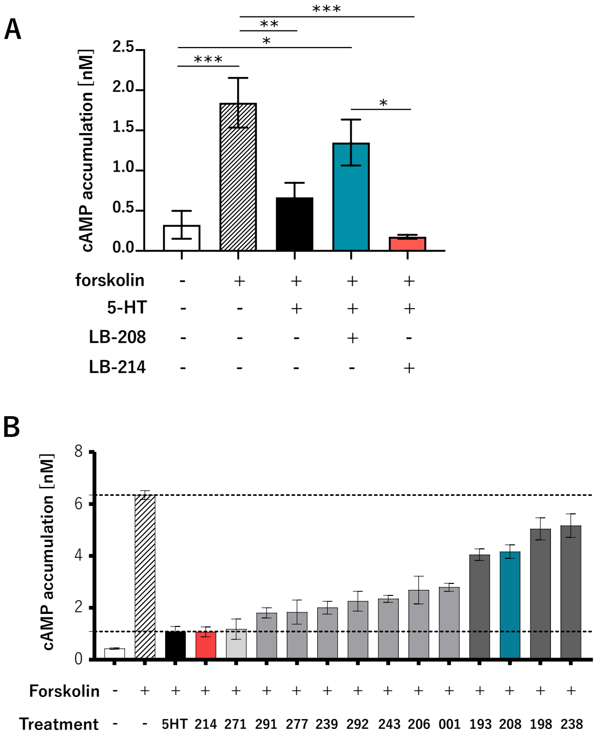



**A)** cAMP accumulation in HTR1B-overexpressing MonoMac-1 AML cells upon treatment with 5-HT, LB-208 or LB-214, in the presence of forskolin. **B)** cAMP accumulation in the same condition upon treatment with different HTR1B antagonists. * $p<0.05$, ** $p<0.005$, $p<0.001$ in Holm-Sidak’s multiple comparisons’ test.
