## Supplementary material for "A first-in-class HTR1B antagonist LB-208 for Acute Myeloid Leukemia": Figure S4

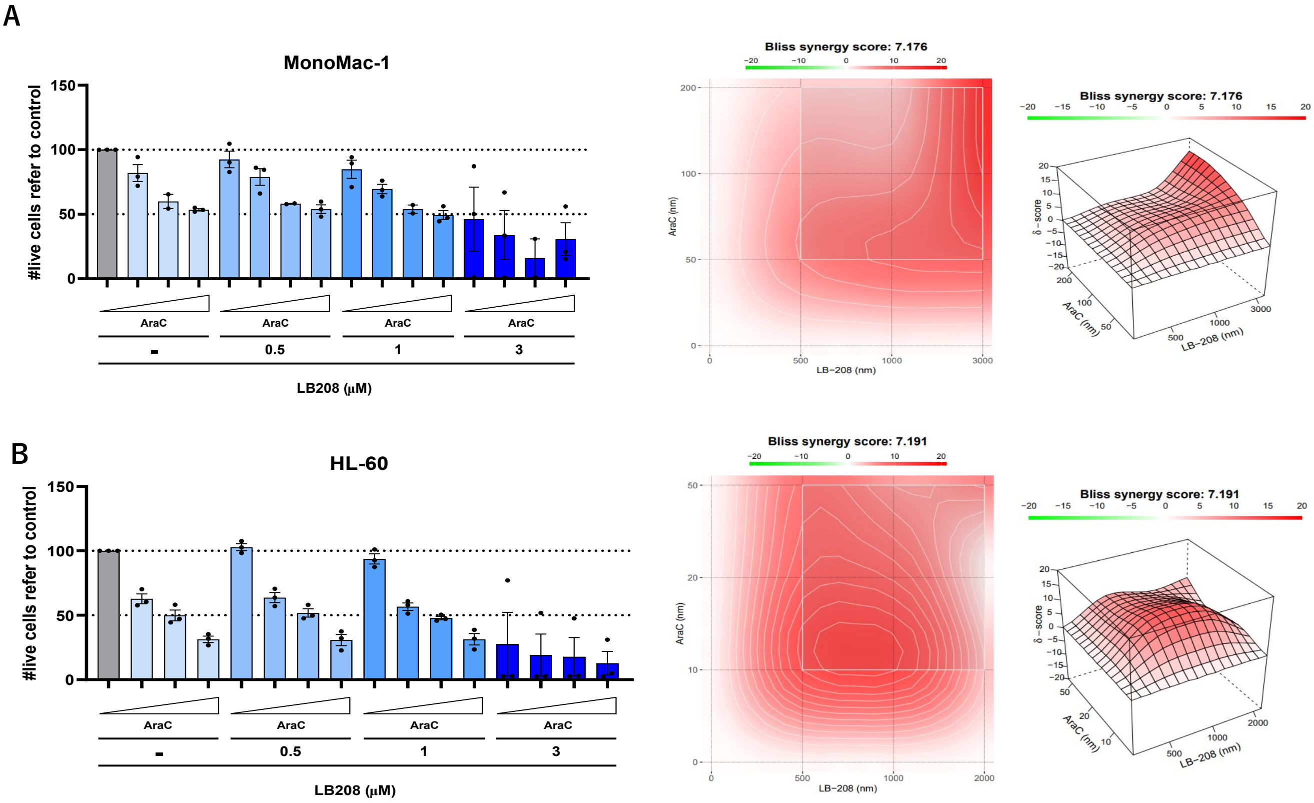


**A)** MonoMac-1 and **B)** HL-60 AML cells were treated with different concentrations of LB-208 and cytarabine, viability was analyzed 48h after by flow cytometry (Frequency of reduction in viability, left) and synergism was calculated (Bliss synergy scores, right).
