## Supplementary material for "A first-in-class HTR1B antagonist LB-208 for Acute Myeloid Leukemia": Figure S5

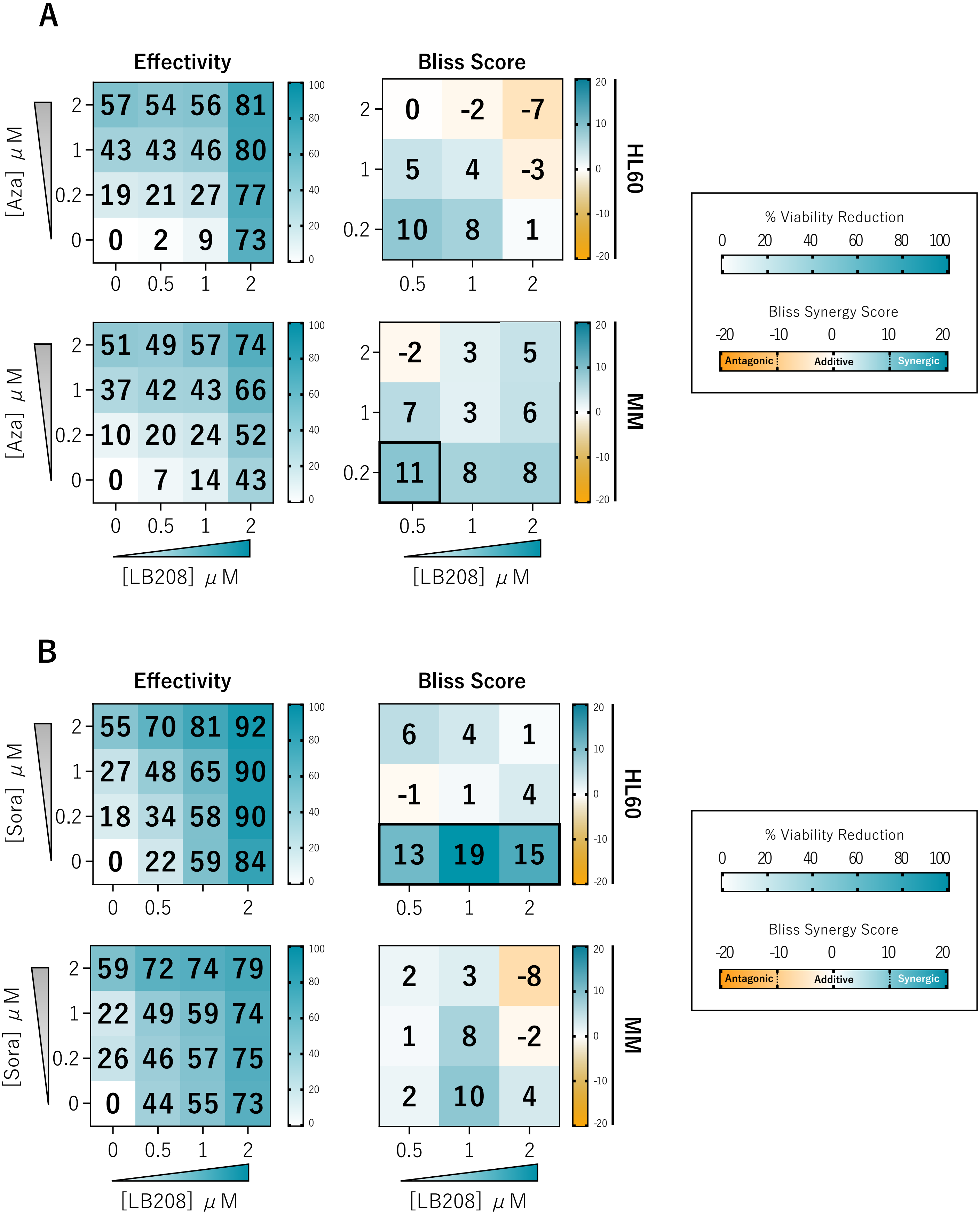


HL60 and MonoMac-1 AML cells were treated with **A)** azacytidine (Aza) or **B)** sorafenib (Sora) in the presence of LB -208 at different concentrations, for 48h. Cell viability was measured by flow cytometry. Effectivity (frequency of reduction in cell viability) and synergism (Bliss score) of each pairwise combination is represented.
