## Supplementary material for "A first-in-class HTR1B antagonist LB-208 for Acute Myeloid Leukemia": Figure S6

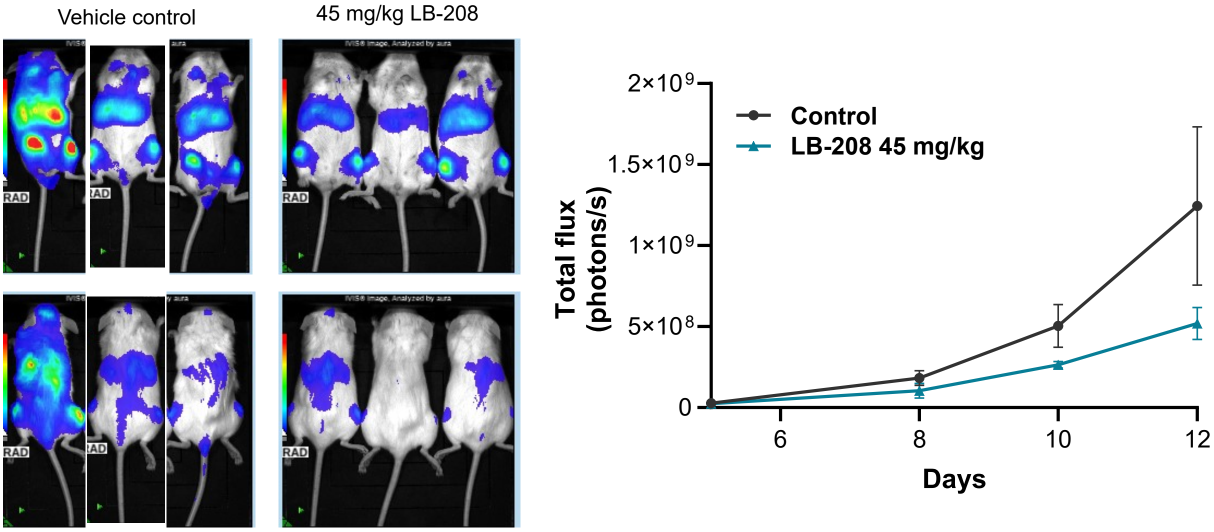



Busufan-conditioned NSG mice were transplanted with $1 x 10^6$ luciferase-expressing (luc+) MonoMac-1 cells intravenously, and leukemic burden was followed by bioluminescence imaging on days 5, 8, 10 and 12. LB-208 was given at 45 mg/kg by oral gavage from day 5 to day 9. $n = 3$. Representative bioluminescence imaging of vehicle-control and 45 mg/kg LB-208 treated group at day 12 (left) and quantification of the leukemic burden (total bioluminescent signal intensity, photons/s) over time (right). Data points represent mean and bars SEM. *** $p < 0.005$ (2-way ANOVA).
