## Supplementary material for "A first-in-class HTR1B antagonist LB-208 for Acute Myeloid Leukemia": Figure S7

**A**

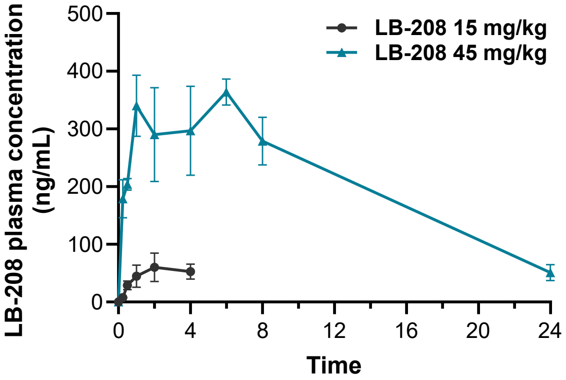



**B**

| PK parameters | Group 1:<br>LB208<br>(15 mg/kg) / PO | Group 2:<br>LB208<br>(45 mg/kg) / PO |
| --- | --- | --- |
| $C_{max}$ (ng/mL) | 60.3 | 364 |
| $T_{max}$ (hr) | 2 | 6 |
| $AUC_{last}$ (hr.ng/mL) | 189 | 5050 |
| $MRT_{last}$ (hr) | 2.28 | 7.48 |

Note: Values are expressed as Mean.

NOD-SCID female mice were treated once 15 and 45 mg/kg LB-208, by oral gavage. n = 3. **A)** Plasma concentrations over 24 h following a single oral dose are represented. **B)** A summary of the non-compartmental pharmacokinetic (PK) parameters for both 15 mg/kg (group 1) and 45 mg/kg (group 2) LB-208 treated mice: maximum observed plasma concentration ($C_{max}$), time to maximum concentration ($T_{max}$), area under the plasma concentration-time curve to the last quantifiable time point ($AUC_{last}$) and mean residence time to the last time point ($MRT_{last}$) is represented as mean values.
