## Supplementary material for "A first-in-class HTR1B antagonist LB-208 for Acute Myeloid Leukemia": Figure S8

## A

| | | | CT | SB9 | SB41 | LB208 | LB214 |
|---|---|---|---|---|---|---|---|
| SOLID TUMOR | Breast | BT-549 | 100 | 67 | 48 | 93 | 90 |
| | | Hs578T | 100 | 63 | 44 | 73 | 91 |
| | | MCF-7 | 100 | 89 | 65 | 37 | 84 |
| | | MDA-MB-231 | 100 | 69 | 37 | 19 | 88 |
| | | MDA-MB-468 | 100 | 85 | 29 | 35 | 34 |
| | | T47D | 100 | 66 | 33 | 35 | 69 |
| | Colon | COLO205 | 100 | 89 | 68 | 65 | 45 |
| | | HCT-15 | 100 | 76 | 30 | 11 | 60 |
| | | HCT-116 | 100 | 87 | 85 | 57 | 57 |
| | | HT-29 | 100 | 21 | 11 | 45 | 53 |
| | | KM12 | 100 | 30 | 39 | 9 | 74 |
| | | SW-620 | 100 | 79 | 83 | 6 | 71 |
| | Lung | A549 | 100 | 82 | 75 | 73 | 51 |
| | | EKVX | 100 | 88 | 64 | 67 | 59 |
| | | HOP-62 | 100 | 96 | 105 | 102 | 86 |
| | | HOP-92 | 100 | 56 | 28 | 73 | 49 |
| | Kidney | 786-0 | 100 | 28 | 12 | 2 | 55 |
| | | A498 | 100 | 42 | 30 | 67 | 75 |
| | | ACHN | 100 | 54 | 40 | 59 | 66 |
| | | CAKI-1 | 100 | 47 | 24 | 90 | 80 |
| | | RFX393 | 100 | 37 | 23 | 11 | 60 |
| | | SN12C | 100 | 62 | 49 | 3 | 51 |
| | | TK-10 | 100 | 50 | 58 | 83 | 64 |
| | | UO-31 | 100 | 70 | 32 | 64 | 61 |
| | Skin | LOX IMVI | 100 | 52 | 58 | 84 | 93 |
| | | M14 | 100 | 3 | 1 | 53 | 71 |
| | | MALME-3M | 100 | 11 | 4 | 88 | 90 |
| | | MDA-MB-435 | 100 | 35 | 2 | 51 | 63 |
| | | SK-MEL-2 | 100 | 39 | 5 | 76 | 82 |
| | | SK-MEL-5 | 100 | 18 | 11 | 73 | 72 |
| | | SK-MEL-28 | 100 | 38 | 2 | 76 | 76 |
| | | HUACC-62 | 100 | 44 | 4 | 82 | 90 |
| | Ovary | NCI/ADR-RES | 100 | 75 | 71 | 47 | 87 |
| | | OVCAR-8 | 100 | 86 | 82 | 37 | 101 |
| | | SK-OV-3 | 100 | 59 | 56 | 78 | 110 |
| | Prost. | DU-145 | 100 | 79 | 73 | 92 | 96 |
| | | PC-3 | 100 | 76 | 70 | 74 | 97 |

## B

| | | | CT | SB9 | SB41 | LB208 | LB214 |
|---|---|---|---|---|---|---|---|
| HEMATOLOGIC NEOPLASMS | Leukemia | Jurkat | 100 | 64 | 74 | 2 | 51 |
| | | K562 | 100 | 26 | 11 | 10 | 49 |
| | | MOLT-4 | 100 | 7 | 1 | 0 | 25 |
| | | SR | 100 | 1 | 0 | 2 | 18 |
| | Lymphoma | HBL2 | 100 | 86 | 120 | 59 | 110 |
| | | GRANTA | 100 | 34 | 1 | 0 | 95 |
| | | RAMOS | 100 | 27 | 15 | 0 | 75 |
| | MM | JJN3 | 100 | 46 | 61 | 42 | 87 |
| | | U266 | 100 | 84 | 117 | 2 | 98 |

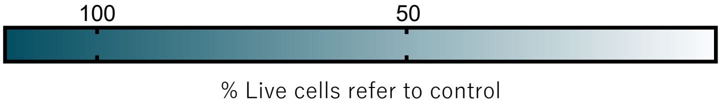



NCI-60 cell lines were treated with vehicle control (DMSO), 5 µM SB-224289 (SB9), 5 µM SB-216641 (SB41), 5 µM LB-208 (LB208), or 5 µM LB-214 (LB214) and viability was assessed 48h after, by flow cytometry. Frequency of live cells, referred to vehicle control, is indicated, in **A)** solid tumor models and **B)** hematologic neoplasms.
