## Supplementary material for "A first-in-class HTR1B antagonist LB-208 for Acute Myeloid Leukemia": Table S2

**Table S2. Concentration–response determinations at the three strongest off-targets of LB-208.**

Competition radioligand binding, duplicate determinations at five concentrations. Reference compounds run concurrently returned affinities in agreement with historical values (serotonin at HTR1D, Ki 0.81 nM; imipramine at the serotonin transporter, Ki 1.5 nM; veratridine at the site-2 sodium channel, Ki 4.4 µM).

| **Target** | **Preparation** | **IC50** | **Ki** | **nH** | **Fold vs HTR1B** |
| --- | --- | --- | --- | --- | --- |
| HTR1B | human recombinant (HeLa), [3H]GR125743 | 15 nM | 7.9 nM | 1.4 | — |
| HTR1D | rat recombinant (CHO), [3H]5-HT | 84 nM | 28 nM | 0.6 | 3.5× |
| Serotonin transporter | human recombinant (CHO), [3H]imipramine | 460 nM | 210 nM | 0.7 | 27× |
| Na+ channel, site 2 | rat cerebral cortex, [3H]batrachotoxin | 900 nM | 810 nM | 1.2 | 103× |
