## Supplementary material for "A first-in-class HTR1B antagonist LB-208 for Acute Myeloid Leukemia": Table S3

**Table S3. Plasma protein binding of LB-208.**

Equilibrium dialysis at 37 °C for 5 h, four replicates per species, quantification by LC-MS/MS (Eurofins Advinus study N5419). LB-208 was stable in all four plasmas over the incubation and the diclofenac control agreed with historical values.

| **Species** | **Unbound fraction, fu (%)** | **Bound (%)** |
| --- | --- | --- |
| Human | 0.19 ± 0.07 | 99.81 |
| Dog | 0.18 ± 0.02 | 99.82 |
| Mouse | 1.34 ± 0.48 | 98.66 |
| Rat | 2.01 ± 0.94 | 97.99 |

Fu, unbound fraction.
