## Supplementary material for "A first-in-class HTR1B antagonist LB-208 for Acute Myeloid Leukemia": Table S4

**Table S4. HTR1B expression in the AML cell line panel correlates with LB-208 sensitivity**

| **Cell line** | **LB-208 EC50 (µM)** | **Surface HTR1B (MFI)** |
| --- | --- | --- |
| HTR1B^wt^-transduced MonoMac-1 | 1.08 | 8755 |
| MonoMac-1 | 3.29 | 4241 |
| Molm-13 | 3.23 | 4226 |
| SKM-1 | 3.6 | 3500 |
| U-937 | 5.69 | 2605 |
| Kasumi-1 | 5.35 | 2203 |
| KG-1 | 5.2 | 693 |
| HL-60 | 3.8 | 338 |

Wt: wildtype; MFI: mean fluorescence intensity.
