## Supplementary material for "A first-in-class HTR1B antagonist LB-208 for Acute Myeloid Leukemia": Table S5

**Supplementary Table S5. Quantitative interaction analysis of LB-208 and cytarabine in the subcutaneous HL-60 model.**

Tumor growth inhibition (TGI) computed on the increment in tumor volume from the start of treatment; Bliss expectation and excess over Bliss additivism (EOB). Five animals per group.

| **Day** | **TGI LB-208** | **TGI Ara-C** | **Combination, observed** | **Bliss expectation** | **Excess over Bliss** |
| --- | --- | --- | --- | --- | --- |
| 21 | 37.1% | 33.1% | 61.0% | 57.9% | +3.1 points |
| 25 | 35.8% | 40.7% | 69.8% | 61.9% | +7.9 points |
| 28 | 40.4% | 41.6% | 74.7% | 65.2% | +9.5 points |
