## Supplementary material for "A first-in-class HTR1B antagonist LB-208 for Acute Myeloid Leukemia": Table S6

**Table S6. Toxicological findings**

| **Species / strain** | **Rat, Sprague-Dawley** | **Dog, Beagle** |
| --- | --- | --- |
| Design | Maximum tolerated dose (single dose) followed by 7-day repeat-dose oral gavage toxicity and toxicokinetics | 28-day repeated-dose oral toxicity and toxicokinetics, with a 14-day recovery period |
| Doses (mg/kg/day) | 100, 300, 600 (repeat-dose phase); up to 2000 as a single dose | 100, 200, 300 |
| Animals per group | 5/sex | 3/sex (main); 2/sex recovery, control and high dose only |
| Regulatory status | Non-GLP dose-range-finding study | GLP (OECD Principles; US FDA 21 CFR Part 58); designed to ICH S9, M3(R2) and S3A |
| Mortality | None | None |
| Clinical signs | None at 100; piloerection, dehydration and nasal discharge from day 5 at 300 and 600; hypoactivity and dark faeces at 600 | Poorly formed or watery faeces and/or emesis at 100, 200 and 300; none during recovery |
| Body weight | Unaffected at 100; dose-related reduction at 300 and 600 (terminal body weight −20% male, −18% female at 600) | Reduced at 100 (females only, ≤7%), 200 (≤17%) and 300 (≤20%); not statistically significant |
| Haematology | Higher erythrocyte count and haemoglobin at ≥300 in males, consistent with haemoconcentration; reticulocytes −63% at 300 and −78% at 600 in males | No test-item-related changes in either sex |
| Coagulation and urinalysis | No significant changes | No test-item-related changes |
| Clinical chemistry | BUN +185% (male) and +156% (female), creatinine +70% and +44%, ALT +254% and AST +220% (males) at 300 |  |
| Organ weights | Kidney weights higher in both sexes at ≥300; liver, thymus and heart weights lower in males at ≥300 | No test-item-related changes |
| Gross pathology | Enlarged kidneys at 300 and 600; small thymus at 600; distended caecum at ≥300 | No test-item-related changes |
| Microscopic findings | Hepatocyte vacuolation, inflammatory cell infiltrates and renal tubular degeneration from 100, adverse at ≥300 | Changes confined to liver and kidney: minimal to mild at 100, mild to marked above 200; adverse and partially reversible |
| Haematopoietic system | Reduced reticulocytes, lower spleen weights and reduced cellularity of bone marrow, thymus and spleen at 300 in both sexes, attributed to stress | Bone marrow (femur and sternum) examined histopathologically and as smears; no test-item-related findings |
| Neurological, ophthalmological and cardiovascular | Not assessed | No abnormalities on neurological, ophthalmological or physical examination at any dose, at the end of treatment and of recovery; no test-item-related ECG changes |
| Target organs | Liver and kidney | Liver and kidney |
| Toxicokinetics | Not tabulated here | Day 28 Cmax 68.5 ng/mL (male) and 28.7 ng/mL (female); AUClast 554 and 343 h·ng/mL at 100 mg/kg/day |
| Point of departure | NOAEL 100 mg/kg/day | Highest non-severely toxic dose 100 mg/kg/day |
